# Chronic erythropoietin excess alters vascular responsiveness and aggravates experimental colitis

**DOI:** 10.64898/2026.12.07.771917

**Authors:** Anika Langer, Sophie Van Welden, Anupam Sinha, Anne Klotzsche-von Ameln, Stephen Ariyeloye, Nadine Otterbein, Anja Krüger, Debby Laukens, Max Gassmann, Triana Lobatón, Triantafyllos Chavakis, Kristin Franke, David Hoogewijs, Mario M. Zaiss, Ben Wielockx

## Abstract

Erythropoietin (EPO) stimulates red blood cell production, but the effects of sustained EPO excess on vascular responses to inflammatory injury remain unclear. Mice constitutively overexpressing EPO (EpoTg6) developed more severe dextran sodium sulfate (DSS)-induced colitis than wild-type (WT) littermates. Colonic vascular expansion and leakage preceded detectable genotype-dependent differences in mucosal injury and leukocyte accumulation. Compared with WT controls, EpoTg6 colonic endothelial cells showed altered expression of leukocyte adhesion and vascular homeostasis genes already at baseline and enrichment of inflammatory gene sets on day 4. EPO treatment initiated four weeks prior to DSS exposure in WT mice also exacerbated colitis. This effect was not significant in mice with endothelial EPO receptor (EPOR) deletion, a pattern consistent with a contribution of vascular EPO signaling. The adhesion-related gene expression changes observed in EpoTg6 mice prior to DSS exposure overlap with those seen in the mucosa of inflammatory bowel disease (IBD) patients. In a separate cohort, patients with IBD in remission and normal hemoglobin levels had higher serum EPO concentrations than controls. The altered vascular response extended beyond the gut, as aortic explants from untreated EpoTg6 mice showed enhanced sprouting *ex vivo*. Together, our experimental findings support a model in which sustained EPO excess perturbs vascular homeostasis at baseline and sensitizes the vasculature to subsequent inflammatory injury. Whether prolonged treatment with erythropoiesis-stimulating agents (ESAs) increases vascular susceptibility to inflammatory injury in patients warrants investigation.

## Introduction

Erythropoietin (EPO) is the primary regulator of erythropoiesis, activating the erythropoietin receptor (EPOR) (1). We previously demonstrated in mice that EPOR signaling in osteoprogenitor cells regulates bone homeostasis and mediates bone loss during prolonged EPO exposure (2). EPO has also been associated with tissue repair and immune regulation. Some of these effects are attributed to signaling through a proposed heteromeric EPOR/β-common receptor complex, which is often referred to as the innate repair receptor (3, 4).

In experimental models of intestinal injury, EPO administration and activation of the innate repair receptor have generally been reported to ameliorate colitis, reduce inflammatory mediator expression and limit tissue damage (3–6). EPO also preserved intestinal epithelial barrier function in experimental neonatal necrotizing enterocolitis (7). These studies have primarily examined EPO administration during or after injury.

However, how sustained EPO excess alters the vascular state before injury and the subsequent response to intestinal inflammation remains poorly understood (8, 9). Prolonged EPO excess accompanied by erythrocytosis may have effects on the vasculature that differ from those of acute EPO exposure. EpoTg6 mice constitutively overexpress human EPO and develop marked erythrocytosis (8). Previous work in this model has described vascular alterations, including endothelial activation, changes to the endothelial surface layer and increased permeability in some tissues (8–10). However, the respective contributions of chronic EPO exposure, erythrocytosis and other adaptations in this model are not readily separated. Studies in individuals with excessive erythrocytosis at high altitude have associated increased blood viscosity with endothelial dysfunction, although hypoxia and other altitude-related physiological adaptations may contribute independently (11, 12).

Given its role in inflammatory bowel disease (IBD), the intestinal microvasculature provides a particularly adequate setting in which to address this question. Endothelial activation, abnormal vascular growth and disruption of the gut vascular barrier can contribute to leukocyte recruitment and increased vascular permeability, potentially amplifying local inflammation (13–15). Experimental colitis studies have reported that vascular barrier dysfunction can precede epithelial barrier disruption and conventional measures of inflammation (16, 17). This temporal sequence makes the vasculature a potential early site at which susceptibility to intestinal injury may become evident.

Here, we show that sustained EPO excess aggravates experimental colitis and alters the vascular response to injury. In EpoTg6 mice, endothelial changes were already present before injury, and vascular dysfunction emerged before detectable differences in mucosal damage. The response to prolonged EPO administration further suggests a direct contribution of endothelial EPOR to this susceptibility. The overlap with adhesion changes in active human IBD, together with higher circulating EPO in a separate remission cohort, provides a clinical context for this model of increased vascular responsiveness. Together, these findings support a second-hit working model in which this EPO-induced pre-existing vascular state predisposes to exaggerated responses upon subsequent injury.

## Methods

### Animals and study design

All strains were maintained on a C57BL/6J background. EpoTg6 mice constitutively overexpressing human erythropoietin were generated by M.G. (18). WT littermates served as controls. To examine endothelial erythropoietin receptor signaling, we crossed our previously described Flk1(p/e):cre line (hereafter Flk1:cre), which targets nearly the entire vascular network except in the lungs (19), with the EpoR-floxed mouse line (2, 20) generating Flk1:cre-EpoR^f/f^ mice (designated EPOR^EC^ throughout the manuscript).

Mice were housed under specific-pathogen-free conditions at the Medical Faculty of Technische Universität Dresden, Germany, in groups of up to five per cage, with a 12-h light/dark cycle and food and water available *ad libitum*. Experiments included male and female mice aged 8–15 weeks, with randomized allocation to experimental groups. For prolonged EPO administration, osmotic pumps (Alzet, Cupertino, CA, USA) delivering recombinant human EPO at 10 U/day were implanted subcutaneously in the dorsal region four weeks before DSS exposure, and treatment continued during the DSS experiment. Systemic erythropoietic responsiveness was assessed by measuring hematocrit. Reduced EpoR expression in EPOR^EC^ mice was assessed in fluorescence-activated cell-sorted colonic endothelial cells by quantitative reverse-transcription PCR (Suppl. Fig. 3). Independent cohorts were examined before DSS exposure and at the indicated time points thereafter. Animal numbers and experimental repetitions are provided in the figure legends. Mice were euthanized by cervical dislocation before tissue collection. All animal procedures followed institutional animal-welfare guidelines and were approved by the Landesdirektion Sachsen, Germany.

### DSS-induced colitis and clinical assessment

Colitis was induced by administering 1.5% dextran sodium sulfate (DSS; molecular weight 36,000–50,000; MP Biomedicals) in the drinking water. Untreated mice served as baseline controls (day 0), and tissue was collected on days 4 and 8 for the principal time-course analysis.

Body weight, stool consistency and rectal bleeding were assessed daily. Weight loss relative to baseline was scored from 0 to 4 as follows: <1%, 1–5%, >5–10%, >10–15% and >15%, respectively. Stool consistency was scored as hard formed stool (0), soft formed stool (1), loose stool (2), mild diarrhea (3) or gross diarrhea (4). Bleeding was scored as absent (0), small blood spots (1), large blood spots (2), deeply red stool or mild rectal bleeding (3), or gross rectal bleeding (4). The disease activity index (DAI) was calculated as the sum of these three scores, ranging from 0 to 12. At each endpoint, colon length was measured from the cecum to the anus before tissue processing and expressed relative to body weight (cm/g).

### Peripheral blood analyses

Peripheral blood was analyzed using an automated Sysmex XE-5000 counter for red blood cells (RBCs), platelets (PLTs), and white blood cell subtypes.

### Colon histology and vascular immunofluorescence

Distal-colon tissue was paraffin-embedded and sectioned at 5 µm. Sections were deparaffinized, rehydrated through graded ethanol, stained with Mayer’s hematoxylin and eosin, and mounted. Images were acquired using a Zeiss Observer Z1 microscope with ZEN software. Histological assessment of H&E-stained distal colon sections included evaluation of crypt architecture, the extent of crypt damage, and the severity of mucosal inflammation. Tissue architecture and injury were evaluated by a pathologist (Prof. Dr. D. Aust, Institute of Pathology, University Hospital Carl Gustav Carus Dresden).

For vascular immunofluorescence, distal-colon pieces were embedded in freezing medium and sectioned at 10 µm. Sections were fixed in ice-cold acetone for 10 min, blocked with 5% goat serum and stained with a rat anti-PECAM-1/CD31 antibody followed by an Alexa Fluor 594-conjugated secondary antibody. Nuclei were counterstained with DAPI. The PECAM-1-positive area was quantified in Fiji and expressed as a percentage of the total tissue area analyzed in each distal-colon section. Section-level measurements were averaged for each mouse.

### Colon-cell isolation, flow cytometry and endothelial-cell sorting

Whole colons were cleared of adjacent tissue and luminal contents, washed in phosphate-buffered saline (PBS), and cut into approximately 0.5 cm pieces. Epithelial cells were removed by two successive 15-min incubations in 2 mM EDTA at 37°C with agitation. The remaining tissue was minced and digested for 1 h at 37°C in DMEM containing 1 mg/ml collagenase II and 2.5 U/ml dispase. Suspensions were vortexed and passed through a 70-µm filter. For leukocyte analysis, cells were incubated with Fc-receptor blocking antibody (anti-CD16/32) and fluorophore-conjugated antibodies against CD45 and the lineage markers required for the relevant analyses. Flow-cytometric analysis was performed on a BD FACSCanto II, and absolute cell counts were obtained using a MACSQuant instrument. Data were analyzed using the corresponding acquisition software and FlowJo. Absolute CD45-positive leukocyte numbers per colon were calculated by combining the proportion of CD45-positive cells among viable singlets measured on the FACSCanto II with the corresponding absolute cell counts obtained using the MACSQuant, accounting for sample dilution and the total volume of the colon-cell suspension. The gating strategy used to determine the CD45-positive fraction is shown in Supplementary Figure 2. For endothelial-cell isolation, CD45-positive cells were depleted using biotinylated anti-CD45 antibody and biotin-binding magnetic beads. The remaining cells were stained for CD45 and CD31, and CD45-negative, CD31-positive cells were isolated using a BD FACSAria II sorter. The following antibodies/beads were used: biotinylated anti-CD45 antibodies (1:200; eBioscience/ Thermo Fisher Scientific; Waltham; USA), anti-CD16/32 (1:100; eBioscience/ Thermo Fisher Scientific; Waltham; USA) and Dynabeads Biotin Binder (Invitrogen/Thermo Fisher Scientific; Waltham; USA) and anti-CD31-APC (1:600; eBioscience/Thermo Fisher Scientific; Waltham; USA).

### Colonic myeloperoxidase activity

Colon tissue was washed, weighed and homogenized in 50 mM potassium phosphate buffer, pH 6.0, containing 0.5% hexadecyltrimethylammonium bromide. Homogenates underwent three freeze–thaw cycles and were centrifuged for 20 min at 4°C. Supernatant was incubated with reaction buffer containing 0.167 mg/ml o-dianisidine dihydrochloride and 0.0005% hydrogen peroxide. Absorbance was measured at 490 nm after 20 min. MPO activity was normalized to the total protein content of each sample and subsequently expressed relative to the WT reference.

### Intestinal permeability

Plasma was collected 4 h after oral administration of 4-kDa FITC-dextran (12 mg per 20 g body weight). Fluorescence was measured using a FLUOstar OPTIMA plate reader with excitation at 485 nm and emission at approximately 520 nm.

### Colonic vascular permeability

Mice were intravenously injected with FITC-labeled lectin (0.05 mg) and 70-kDa Texas Red–dextran (0.25 mg) simultaneously and subsequently anesthetized with ketamine/xylazine. Ten minutes after injection, mice were perfused with 20 ml PBS followed by 20 ml 2% paraformaldehyde. The distal 1.5 cm of the colon was divided into 0.5-cm segments, embedded in Tissue-Tek OCT compound (Sakura) and frozen at −80°C. Sections (10 µm) were prepared using a CryoStar NX50 cryostat (Thermo Fisher Scientific), fixed with ice-cold acetone and counterstained with DAPI (0.1 µg/ml). Slides were mounted using fluorescence mounting medium (Dako). Fluorescence images were acquired at 20× magnification using a Zeiss Observer Z1 microscope equipped with ApoTome and ZEN 2012 imaging software. FITC and Texas Red channels were overlaid to identify extravascular dextran-positive leakage sites relative to lectin-labeled vessels. Extravascular Texas Red-dextran-positive leakage sites were counted in three colon sections per mouse and averaged to obtain one value per animal. Results are expressed as leakage sites per section.

### Angiogenesis-associated protein profiling

The distal 1.5 cm of each colon was homogenized in 500 µl PBS containing complete protease inhibitor cocktail (Roche) using a Precellys homogenizer (Peqlab). Triton X-100 was added to a final concentration of 1%, and homogenates were frozen, thawed and centrifuged at 10,000 × g for 5 min to remove cellular debris. Protein concentrations were determined using a Pierce BCA protein assay kit (Thermo Fisher Scientific).

Lysates were pooled by genotype, and 300 µg total protein per pool was analyzed using the Proteome Profiler Mouse Angiogenesis Array Kit (R&D Systems), according to the manufacturer’s instructions. Signals were acquired using a Fusion FX imaging system (Vilber Lourmat), and spot pixel densities were quantified using ImageJ 1.45s/Fiji. Relative signal intensities were used to describe differences in angiogenesis-associated proteins between WT and EpoTg6 samples. Pooled-sample measurements were interpreted descriptively; individual array spots were not considered as independent biological replicates.

### RNA isolation and quantitative PCR

RNA was isolated from sorted colonic endothelial cells using RNeasy reagents (Qiagen). Reverse transcription and quantitative PCR were performed as previously described (21) using EvaGreen-based detection on a Bio-Rad CFX384 system. Relative EpoR expression was calculated using the ΔΔCt method with *EF2* and *mTBP* as reference genes and expressed relative to the control group. Primer sequences are listed in Supplementary Table 1.

### Endothelial RNA sequencing and differential-expression analysis

Colonic endothelial cells were isolated from WT and EpoTg6 mice before DSS exposure and after four days of DSS treatment, with three biological samples per genotype (3 mice per group) at each time point. Differential-expression analyses compared EpoTg6 with WT separately at each time point. RNA sequencing libraries were prepared using the SmartSeq2 protocol and sequenced on an Illumina NovaSeq 6000 platform. Reads were filtered using Illumina FASTQ filter and adapter-trimmed with Cutadapt before alignment to the mouse reference genome GRCm38 using STAR and GENCODE M12 annotation. Gene-level read counts were generated using HTSeq v0.6.1p1 with reverse-stranded counting, union mode and a minimum alignment quality of 20. Positive log□ fold changes indicate higher expression in EpoTg6 cells and negative values indicate lower expression. Adjusted P values were used to identify statistically supported gene-level differences.

### Gene-set enrichment and expression visualization

Gene set enrichment analysis was performed using GSEAPreranked on the baseline and day-4 EpoTg6-versus-WT comparisons. Genes were ranked by the negative natural logarithm of the unadjusted differential-expression P value, multiplied by the sign of the log□ fold change, such that positive scores indicated higher expression in EpoTg6 endothelial cells. Gene sets from the GO, KEGG and Hallmark collections were analyzed. The archived GO and KEGG analyses used mouse-mapped MSigDB v7.2 gene sets, weighted enrichment scoring, 1,000 permutations, mean-division normalization and gene-set size limits of 2–500 genes. An FDR q value <0.25 was used as an exploratory enrichment threshold.

Day-4 sample-level heatmaps display row-wise Z scores of log□ -transformed normalized expression values after addition of a pseudocount of 1. Genes were ordered by their biological grouping. Baseline comparative panels display gene-level log□ fold changes rather than sample-level expression. Significance markers denote adjusted P <0.05, as defined in the figure legends. Leading-edge annotations indicate membership in the leading-edge subsets of the specified GSEA gene sets. The additional baseline panel was selected through exploratory assessment of significant baseline expression differences and published functions in endothelial adhesion, junctional organization, matrix regulation and vascular growth. It was not treated as an independently validated gene signature.

### Human colonic biopsies and serum EPO measurements

The retrospective, single-center, observational study included two cohorts from Ghent University Hospital in Belgium. Previously collected biopsy samples stored at the Ghent University Hospital IBD Biobank (FAGG BB190100) were used. Colonic biopsies were collected from endoscopically inflamed mucosa in 25 IBD patients and from endoscopically normal mucosa of 31 non-inflammatory controls who were undergoing screening or surveillance colonoscopies. Patient characteristics are provided in Supplementary Table 2A.

The serum cohort included 44 adults with IBD in clinical and biochemical remission (35 with Crohn’s disease and 9 with ulcerative colitis), as well as 30 controls who were recruited from among hospital department staff and individuals undergoing screening or surveillance colonoscopies. In this serum cohort, IBD patients had received immunosuppressants (azathioprine, methotrexate, or mercaptopurine) and/or biologics (infliximab, adalimumab, or vedolizumab) for at least four months. Clinical remission was defined as a Harvey-Bradshaw index of ≤3 for Crohn’s disease or a Mayo score of ≤1 for ulcerative colitis. Biochemical remission was defined as a C-reactive protein concentration of less than 10 mg/L. Patients were excluded if they experienced a flare or required corticosteroids within the previous six months; had a current or previous malignancy; had a hemoglobin level below 11.8 g/dL; or had a transferrin saturation below 20%. All patients included in the serum EPO analysis had normal hemoglobin levels. Transferrin saturation data were unavailable for the control group. Cohort characteristics are provided in Supplementary Table 2B. The study was conducted in accordance with the Declaration of Helsinki and was approved by the Ghent University Hospital Ethics Committee (BC-07713). All participants provided written informed consent.

Total RNA was extracted from colonic mucosal biopsies using the RNeasy Mini Kit (Qiagen) and reverse transcribed using the iScript cDNA Synthesis Kit (Bio-Rad). *MADCAM1, ICAM1, VCAM1, VWF, SELE,* and *SELP* expression was measured using a LightCycler 480 II (Roche) with SensiMix SYBR No-ROX (Bioline) and 250 nM of each primer. The cycling program consisted of an initial step at 95 °C for 10 min, followed by 45 cycles of 95 °C for 10 s and 60 °C for 1 min. Reactions were run in duplicate, and expression was normalized to the stably expressed reference gene *SDHA* and reported as normalized relative quantities. Primer sequences and PCR efficiencies are listed in Supplementary Table 3.

Serum EPO concentrations were measured by ELISA (BioLegend) according to the manufacturer’s instructions.

### Aortic-ring sprouting assay

*Ex vivo* angiogenic sprouting was assessed using a modified mouse aortic-ring assay (22). Thoracic aortae from untreated WT and EpoTg6 mice were dissected, cleared of surrounding adipose tissue and side branches, flushed with Opti-MEM (Thermo Fisher Scientific), and cut into approximately 0.5-mm rings. Rings were maintained overnight in serum-free Opti-MEM at 37°C in a humidified 5% CO□ atmosphere before individual embedding in type I collagen (Millipore) in 96-well plates. Each well received 150 µl Opti-MEM supplemented with 2.5% fetal bovine serum and 1% penicillin–streptomycin. Medium was replaced on day 3, and cultures were fixed on day 5 with 4% paraformaldehyde. For acute-treatment experiments, WT rings were cultured with EPO (0.5 U/ml; NeoRecormon), TNFα (20 ng/ml; PeproTech), or their combination.

Fixed rings were permeabilized with 0.25% Triton X-100 and stained with FITC-conjugated Griffonia simplicifolia isolectin B4 (10 µg/ml; Sigma-Aldrich) to visualize endothelial sprouts. Tiled fluorescence images and z-stacks covering the rings and their outgrowth were acquired using an Olympus spinning-disk microscope. Image projections were generated using Arivis Vision4D, and ring perimeter, sprout number and individual sprout lengths were measured using ImageJ.

Sprout number was expressed per ring, and total sprout length was normalized to ring perimeter. Sprout-length distributions were calculated as the percentage of sprouts per ring within four categories: 0–50, >50–100, >100–200 and >200 µm. The genotype comparison included 29–30 rings from four donor mice per genotype.

### Statistical analysis

Statistical analyses were performed using GraphPad Prism (version 11.1.0). Normality was assessed using the Shapiro–Wilk test. For comparisons between two independent groups, normally distributed data were analyzed using an unpaired t-test with Welch’s correction for unequal variances, and non-normally distributed data were analyzed using the Mann–Whitney U test. Tests were two-sided unless otherwise specified in the figure legends.

Longitudinal clinical scores in WT and EpoTg6 mice were analyzed by two-way ANOVA with time and genotype as factors. The P values reported in Figure 1A–D are for the time × genotype interaction. The area under the disease activity index curve (DAI AUC) was calculated for each mouse using the trapezoidal method and compared between genotypes using an exact, two-sided Mann–Whitney U test. In the prolonged EPO administration experiments, body-weight change, stool consistency, rectal bleeding and DAI were analyzed separately within each genotype using mixed-effects models fitted by restricted maximum likelihood (REML). Time was the repeated factor, and EPO treatment was the between-subject factor. The time × treatment interaction was assessed with the Geisser–Greenhouse correction.

**Figure 1.**
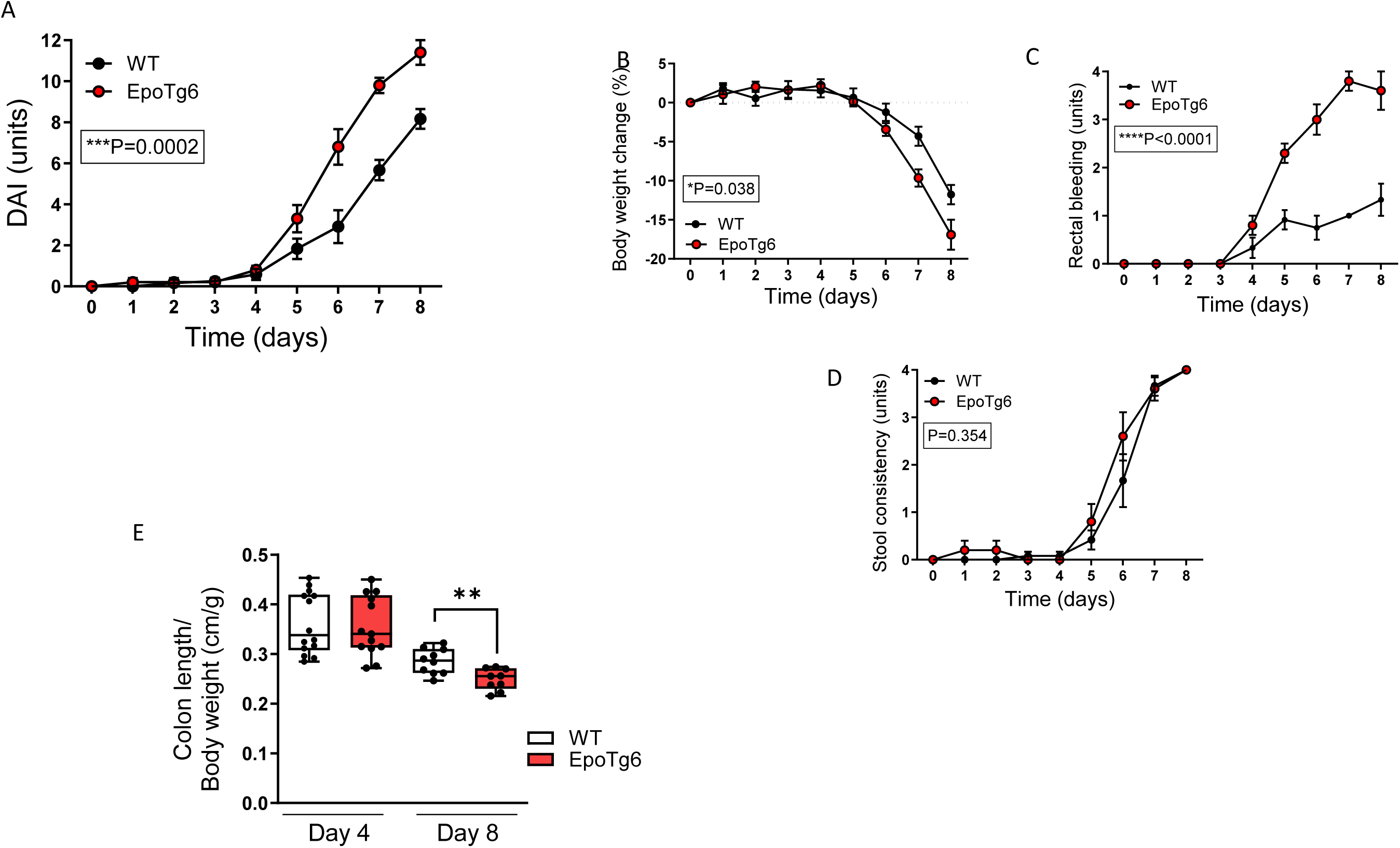
Chronic EPO overexpression aggravates DSS-induced colitis. WT and EpoTg6 mice received 1.5% DSS in the drinking water and were monitored over eight days. (A–D) Time courses of disease activity index (DAI; A), body weight changes relative to day 0 (B), rectal bleeding score (C), and stool-consistency score (D) (n=6/5). (E) Colon length normalized to body weight on days 4 and 8, expressed as cm/g. All panels are representative of at least 5 independent experiments. P values for the longitudinal comparisons are displayed in A–D. Statistical significance in A–D was assessed by two-way ANOVA with time x genotype interaction. Points in E represent individual mice and data are represented as box & whisker plots showing all data points with whiskers from min to max. Statistical significance was determined in unpaired t-test with Welch’s correction (**P<0.01).

Peripheral blood parameters were analyzed by two-way ANOVA with genotype and condition (baseline or day 8 of DSS treatment) as factors. Šídák-adjusted comparisons were used to compare genotypes within each condition and conditions within each genotype.

Multiple tissue sections or imaging fields from the same mouse were treated as subsamples and summarized to yield one value per animal. Aortic-ring outcomes were analyzed at the ring level. For each of the four sprout-length categories, the percentage of sprouts per ring was compared between genotypes using an unpaired Welch’s t-test, with Bonferroni correction across the four comparisons.

## Results

### Chronic EPO overexpression aggravates the clinical course of DSS-induced colitis

To determine how sustained EPO excess affects susceptibility to intestinal injury, we induced DSS colitis in EpoTg6 mice and WT littermates. Before DSS exposure, EpoTg6 mice had higher hematocrit and circulating red blood cell (RBC) concentrations and lower platelet concentrations (Supplementary Figure 1A). Total leukocyte concentrations and the major circulating leukocyte populations were comparable between genotypes (Supplementary Figure 1B).

Disease activity diverged over time between genotypes (P = 0.0002; Figure 1A), and cumulative disease activity was higher in EpoTg6 mice (WT= 15.25; EpoTg6= 27.0; P = 0.007). This phenotype was reflected by greater body-weight loss (P = 0.038; Figure 1B) and rectal bleeding (P < 0.0001; Figure 1C), whereas stool-consistency trajectories did not differ significantly (P = 0.354; Figure 1D). By day 8, colon length normalized to body weight was also lowered in EpoTg6 mice (Figure 1E). RBC concentrations and hematocrit declined during DSS treatment in EpoTg6 mice but remained above WT levels at day 8 (Supplementary Figure 1A). Despite the aggravated disease course, circulating neutrophils increased significantly after DSS in WT mice, whereas no significant increase was detected in EpoTg6 mice (Supplementary Figure 1B). To define the tissue changes underlying the more severe clinical phenotype, we next assessed mucosal injury and local inflammatory cell accumulation in the colon.

### Aggravated intestinal inflammation emerges during the later phase of DSS colitis in EpoTg6 mice

To further define the intestinal pathology underlying the aggravated clinical phenotype, we assessed tissue damage and local inflammation during DSS treatment. Histological assessment of the distal colon revealed no apparent genotype-dependent differences on day 4, whereas EpoTg6 mice showed more severe mucosal injury and inflammation than WT littermates by day 8 (Figure 2A). Colonic CD45^+^ cell counts followed the same pattern, with higher counts in EpoTg6 mice on day 8 (Figure 2B). Colonic myeloperoxidase (MPO) activity was also markedly higher in EpoTg6 mice on day 8, consistent with greater local neutrophil accumulation in the colon (Figure 2C). This contrasted with the increase in circulating neutrophils observed only in WT mice after DSS (Supplementary Figure 1B), suggesting enhanced neutrophil recruitment and/or retention within the inflamed EpoTg6 colon.

**Figure 2.**
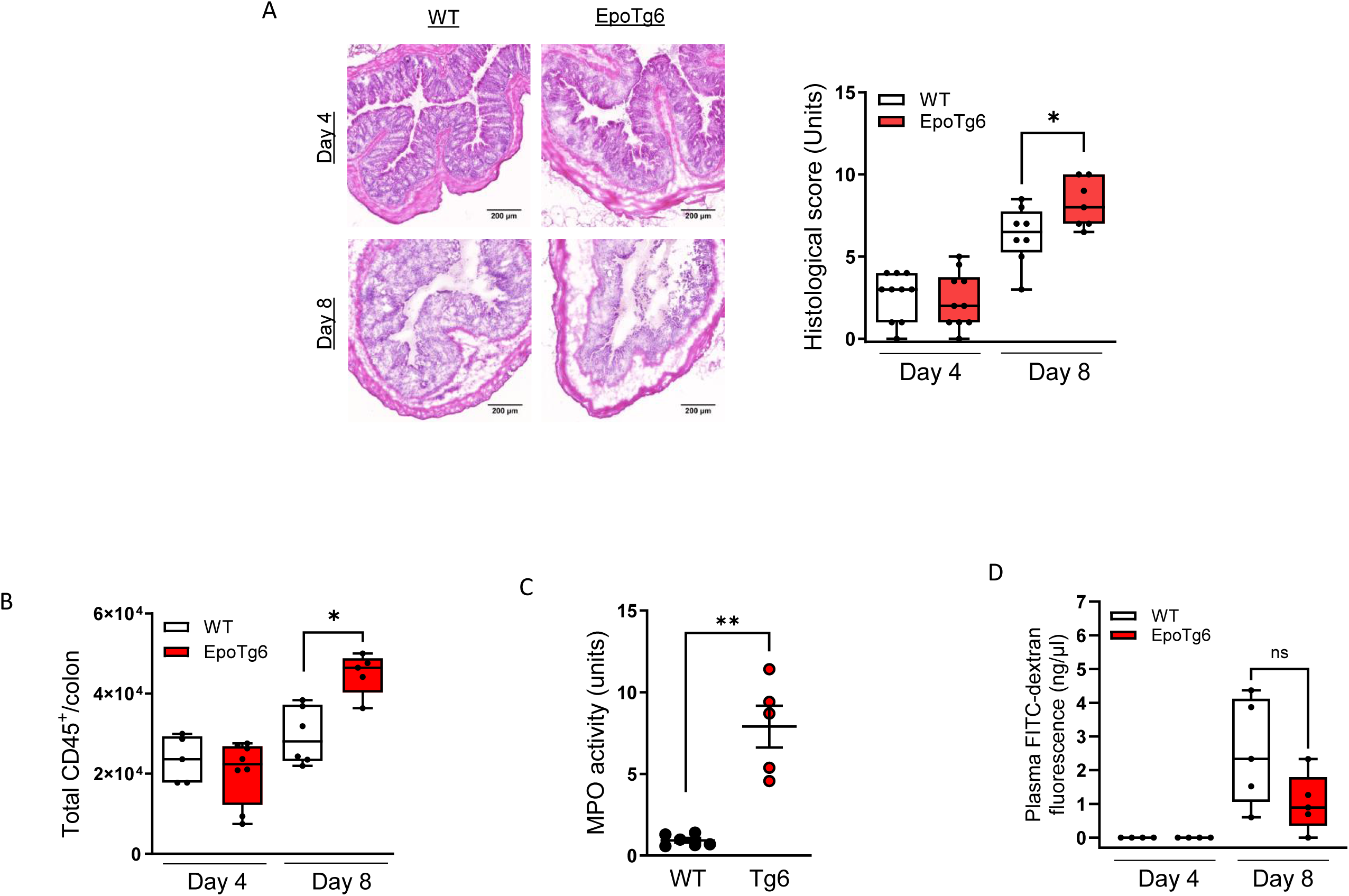
Colonic tissue injury and inflammation diverge during the later phase of DSS colitis. WT and EpoTg6 mice were examined after four or eight days of DSS treatment. (A) Representative H&E-stained distal-colon sections and corresponding histological injury scores. Scale bars, 200 µm. (B) Total numbers of CD45-positive cells per colon, determined by flow cytometry using the gating strategy in Supplementary Figure 2. (C) Colonic myeloperoxidase (MPO) activity on day 8, expressed in relative units. (D) plasma FITC-dextran fluorescence four hours after oral administration, used to assess intestinal permeability on days 4 and 8. Individual points represent mice. Data in A, B and D are represented as box & whisker plots showing all data points with whiskers from min to max; C is represented as mean ± SEM. All panels are representative of at least 2 independent experiments. Statistical significance was determined using a Mann–Whitney U-test or unpaired t-test with Welch’s correction (ns: not significant; *P<0.05; **P<0.01).

After oral administration of 4-kDa FITC-dextran, plasma fluorescence was low in both genotypes on day 4 and increased by day 8, with no significant genotype difference at either time point (Figure 2D). Thus, the greater mucosal injury and leukocyte accumulation in EpoTg6 mice emerged by day 8, without a detectable genotype difference in intestinal permeability.

### Vascular remodeling is an early event in the aggravated DSS response of EpoTg6 mice

Since tissue damage and inflammatory cell accumulation did not yet differ between genotypes at day 4, we examined whether vascular alterations preceded these changes. Baseline PECAM-1 (CD31)-positive vascular area was comparable between WT and EpoTg6 mice but was significantly increased in EpoTg6 mice after four days of DSS, with a more pronounced difference by day 8 (Figure 3A). To assess whether this vascular expansion was accompanied by impaired barrier integrity, we intravenously co-injected FITC-labeled lectin and 70-kDa Texas Red–dextran to visualize perfused vessels and extravascular leakage, respectively. Although baseline leakage was comparable, dextran extravasation was greater in EpoTg6 than in WT mice on day 4 and remained higher on day 8 (Figure 3B). Thus, vascular expansion and barrier dysfunction were early features of the EpoTg6 response to DSS, preceding detectable genotype differences in tissue damage and local inflammatory cell accumulation.

**Figure 3.**
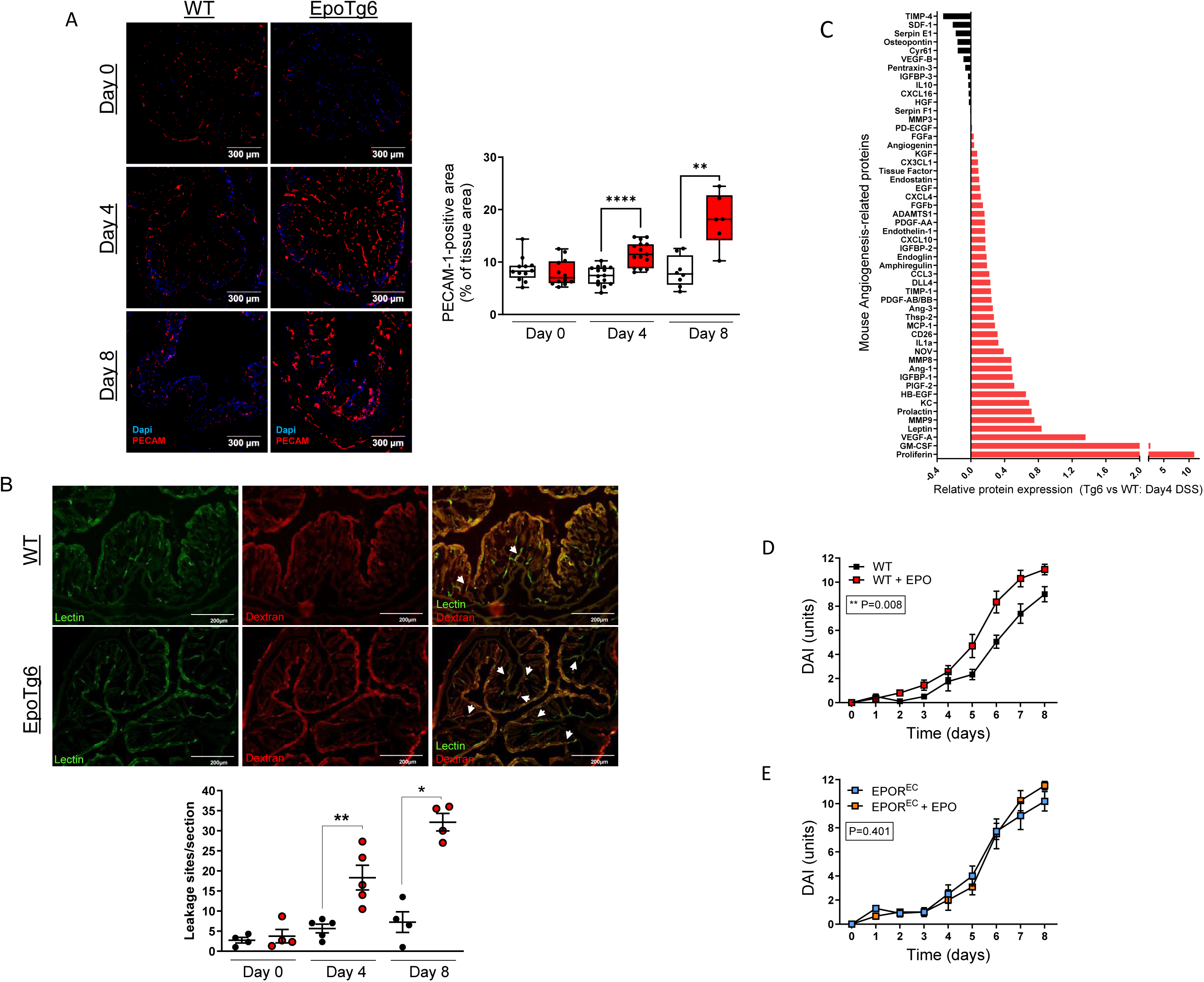
Early colonic vascular remodeling and leakage accompany EPO-associated disease susceptibility. (A) Representative distal-colon immunofluorescence images and quantification of PECAM-1/CD31-positive vascular area in WT and EpoTg6 mice before DSS exposure and on days 4 and 8. Scale bars, 300 µm. (B) Representative day-8 colon sections following intravenous administration of FITC-lectin (green) and 70-kDa Texas Red-dextran (red), with quantification of vascular leakage on days 0, 4 and 8. Vascular leakage was quantified by counting extravascular Texas Red-dextran-positive sites in three colon sections per mouse. Each data point represents the mean number of leakage sites per section for one mouse. Arrowheads indicate extravascular dextran signal close to FITC+ vessels. Scale bars, 200 µm. (C) Angiogenesis-associated protein signals in pooled distal-colon lysates collected on day 4, measured using a mouse angiogenesis protein array. Red and black bars indicate higher and lower relative signals in EpoTg6 versus WT colon, respectively. (D,E) DAI progression during DSS treatment in WT mice (n=9/10) (D) and mice with endothelial deficient *EpoR* expression (EPOR^EC^; E) (n=5/6), with or without prolonged EPO administration (EPO was delivered by osmotic pumps for four weeks before and throughout DSS treatment). Data in both graphs are a combination of 2 independent experiments. DAI progression in D and E was analyzed separately within each genotype using a mixed-effects model (REML), with time as the repeated factor and EPO treatment as the between-subject factor. Displayed P values refer to the time × EPO-treatment interaction. Statistical significance in A and B was determined using a Mann–Whitney U-test (*P<0.05; **P<0.01; ****P<0.0001). Individual points represent mice. Data in A is represented as box & whisker plots showing all data points with whiskers from min to max; B is represented as mean ± SEM.

We next examined the angiogenesis-associated tissue environment using a protein array on pooled distal-colon lysates collected on day 4. 39 of 52 proteins showed higher relative signals in EpoTg6 than in WT tissue (Figure 3C). Prominent increases included proliferin, GM-CSF and VEGF-A, factors implicated in endothelial migration, angiogenesis, vascular permeability and inflammatory myeloid activity (23–26). The day-4 vascular phenotype was thus accompanied by higher signals for proteins associated with vascular growth, permeability and myeloid activity.

### Endothelial EPOR signaling may contribute to EPO-mediated disease sensitization

To determine whether prolonged EPO exposure aggravates DSS colitis and whether endothelial EPOR signaling contributes to this response, we studied WT and Flk1:cre-EpoR^f/f^ (hereafter EPOR^EC^) mice. Osmotic pump delivery of hEPO began four weeks before DSS exposure and continued throughout DSS treatment. EpoR expression was reduced by approximately 70% in sorted EPOR^EC^ colonic endothelial cells, while hEPO increased hematocrit in both genotypes, confirming preserved systemic erythropoietic responsiveness (Supplementary Figure 3A,B).

hEPO aggravated DAI progression in WT mice (time × EPO interaction, P = 0.0081; Figure 3D), whereas no significant time × EPO-treatment interaction was detected in EPOR^EC^ mice (P = 0.401; Figure 3E). Increased body-weight loss and rectal bleeding accounted for the WT response, without a significant effect on stool consistency (Supplementary Figure 3C,D). Colon length normalized to body weight was not significantly altered in either genotype (Supplementary Figure 3E). This pattern is consistent with a contribution of endothelial EPOR signaling to the aggravation of colitis by prolonged EPO exposure.

### Early endothelial reprogramming accompanies vascular dysfunction in EpoTg6 mice

To characterize the early vascular phenotype, we profiled colonic endothelial cells from WT and EpoTg6 mice after four days of DSS. At this time point, EpoTg6 mice already showed a larger PECAM-1-positive vascular area and more vascular leakage than WT mice, while mucosal injury and leukocyte accumulation did not yet differ detectably (Figure 4A and Supplementary Figure 4A–E).

**Figure 4.**
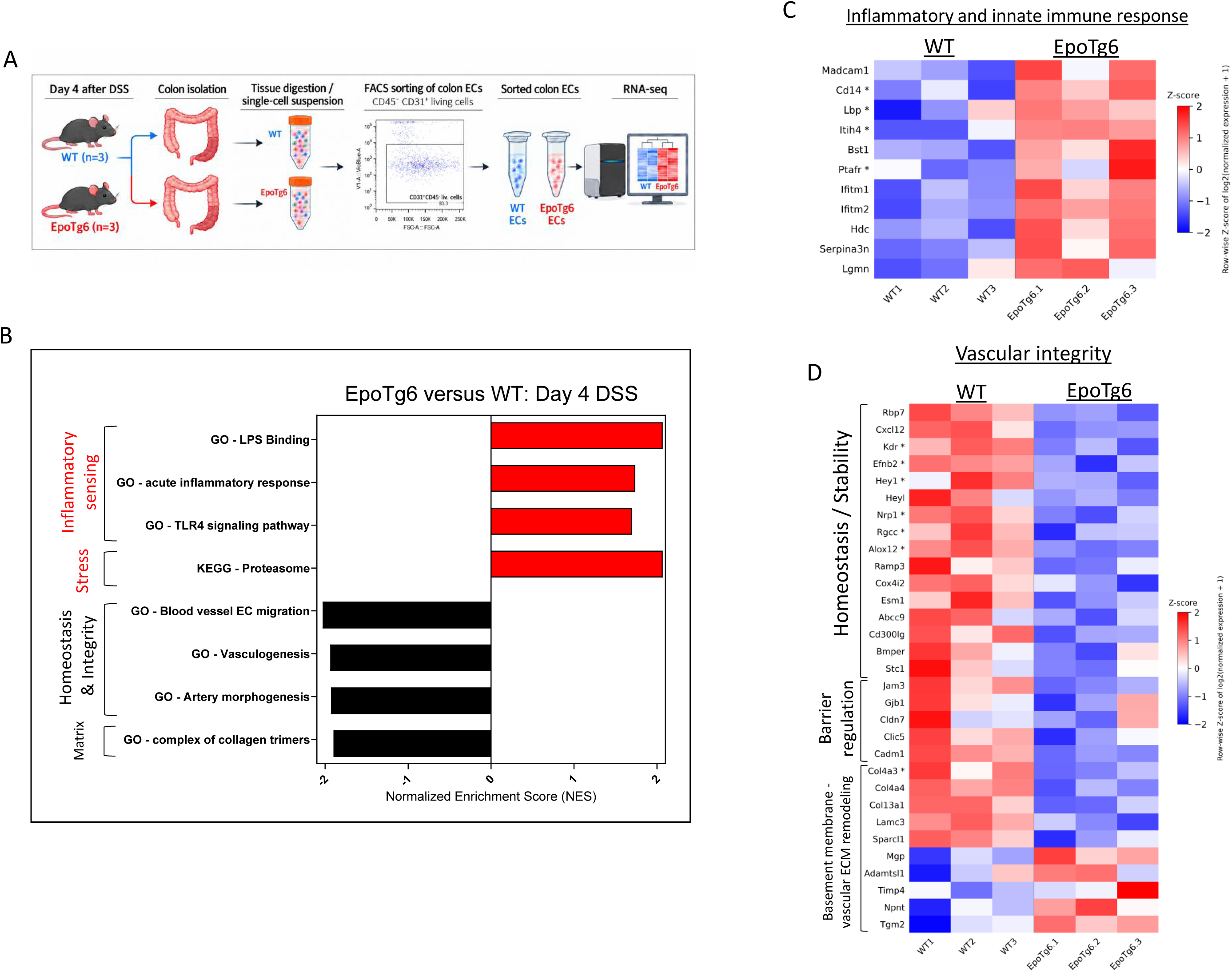
Day 4 colonic endothelial transcripts link inflammatory sensing to altered vascular homeostasis. (A) Experimental workflow for RNA sequencing of viable CD45-negative, CD31-positive colonic endothelial cells isolated from WT and EpoTg6 mice after four days of DSS treatment (n = 3 biological samples per genotype). (B) Selected gene sets from collection-specific GSEA Pre-ranked analyses, comprising seven Gene Ontology (GO) gene sets and the KEGG proteasome pathway. Bars show normalized enrichment scores (NES); positive scores indicate enrichment toward higher expression in EpoTg6 cells and negative scores toward lower expression. All displayed sets meet FDR q <0.25 on day 4. (C,D) Sample-level heatmaps of 11 inflammatory and innate-immune-response-associated genes (C) and 31 genes grouped by vascular homeostasis, barrier regulation and basement-membrane/extracellular-matrix functions (D). All displayed genes have adjusted P <0.05 for the day-4 EpoTg6-versus-WT comparison. Colors represent row-wise Z scores of log (normalized expression + 1), displayed from −2 to +2. Each column represents one sample. Asterisks beside gene names identify membership in a day-4 leading-edge subset of at least one of the seven GO sets displayed in B. Functional groupings provide biological context and are not independent pathway tests.

In EpoTg6 endothelial cells, gene set enrichment analysis identified positive enrichment of GO gene sets related to microbial sensing and acute inflammation, including lipopolysaccharide binding, Toll-like receptor 4 signaling and acute inflammatory response. The KEGG proteasome pathway was also positively enriched. GO gene sets related to artery morphogenesis, vasculogenesis, blood vessel endothelial cell migration and the complex of collagen trimers were negatively enriched (Figure 4B). The greater vascular area observed on day 4 thus coincided with inflammatory enrichment and reduced representation of programs associated with vascular organization.

Heatmaps of selected differentially expressed genes illustrated this pattern at the gene level (Figure 4C,D). Inflammatory and innate immune response genes showed higher expression, while many genes associated with endothelial identity, vascular signaling and junctional regulation showed lower expression. Matrix-associated genes changed in both directions. A subset of the displayed genes belonged to the leading edge of one or more of the GO gene sets shown in Figure 4B.

Together, these findings associate the early vascular leakage and expansion with inflammatory endothelial activation and altered vascular homeostasis.

### Baseline endothelial alterations precede vascular dysfunction in EpoTg6 mice

To determine which features of the day-4 endothelial profile were already present before DSS exposure, we examined baseline expression differences for the genes shown in Figure 4C,D via RNAseq. Several inflammatory and innate immune response genes, including *Madcam1, Cd14, Bst1, Ptafr* and *Hdc*, were already expressed at higher levels in EpoTg6 mice (adjusted P < 0.05, Figure 5A). Of the 31 vascular-associated genes shown in Figure 4D, 16 were also differentially expressed at baseline, all in the same direction as on day 4 (Figure 5B). All seven GO gene sets shown in Figure 4B had concordant enrichment directions at the two time points (Supplementary Figure 5A).

**Figure 5.**
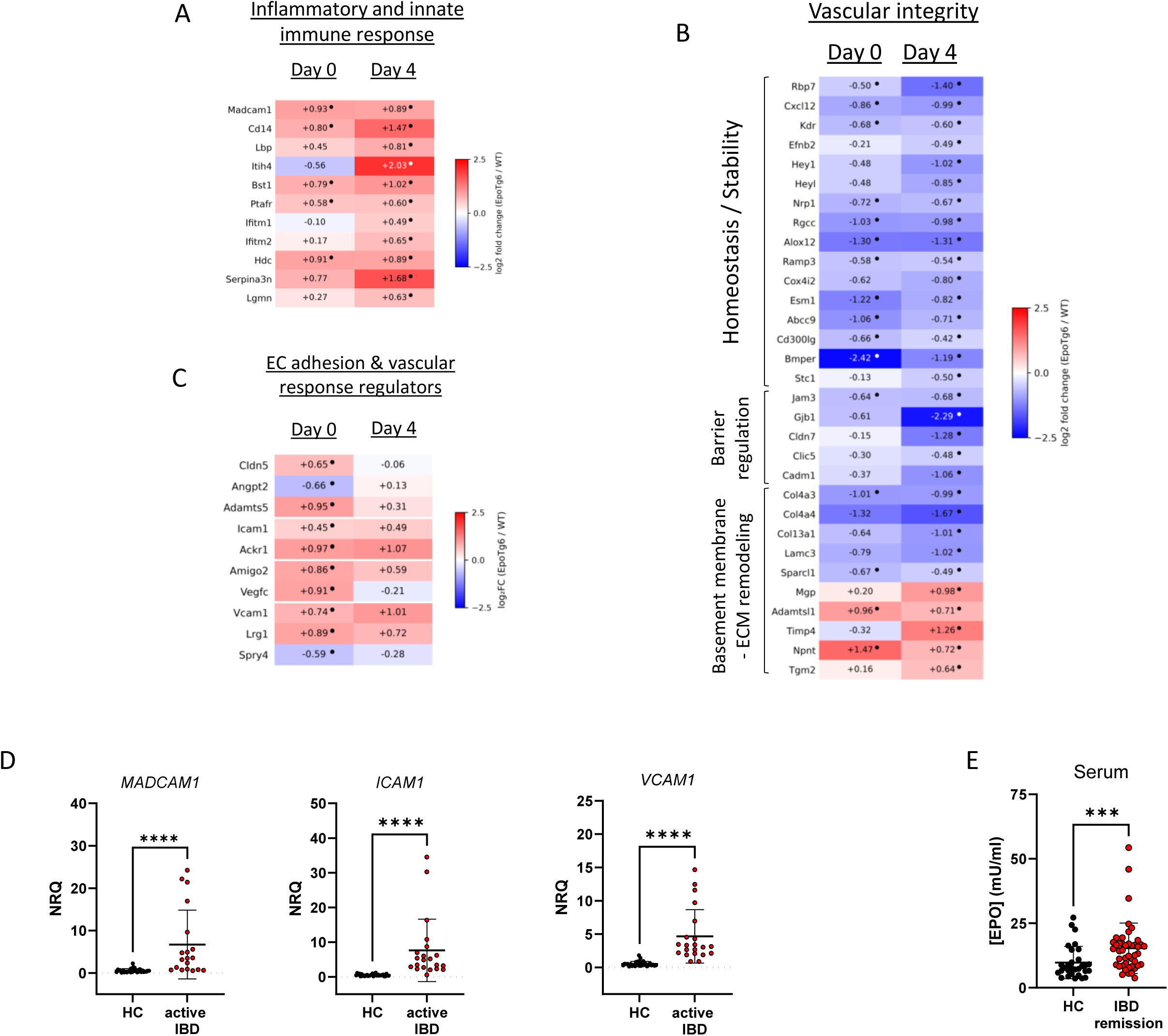
Baseline (day 0) endothelial differences overlap with the day-4 profile and include additional vascular response regulators. Heatmaps compare gene-level log fold changes in colonic endothelial cells from EpoTg6 versus WT mice before DSS exposure (day 0) and after four days of DSS treatment (day 4). (A,B) The inflammatory and innate-immune-response-associated genes (A) and vascular genes (B) displayed in Figure 4C,D, in the same order and functional groups. (C) Genes associated with junctional/matrix regulation, endothelial adhesion, survival or vascular growth responses from the baseline differential-expression results with adjusted P <0.05 on day 0 but not on day 4. Values within cells are log fold-change estimates; red and blue indicate higher and lower expression in EpoTg6 cells, respectively, on a common scale from −2.5 to +2.5. Raised dots mark adjusted P <0.05 at the corresponding time point. Each column represents a genotype contrast (n=3 biological samples per genotype at each time point). (D) Relative expression of *MADCAM1, ICAM1* and *VCAM1* in colonic mucosal biopsies from healthy controls (HC) and patients with active IBD. Transcript levels were measured by RT-qPCR, normalized to SDHA and expressed as normalized relative quantities (NRQ). Each dot represents one participant. Horizontal lines and error bars indicate mean ± SD. The analysis included 31 controls per gene, 19 patients for *MADCAM1* and 21 patients each for *ICAM1* and *VCAM1*. (E) Serum EPO concentrations measured by ELISA in healthy controls (HC, n = 30) and in a separate cohort of patients with IBD in clinical and biochemical remission who had normal hemoglobin concentrations (n = 44). Each dot represents one participant. Horizontal lines and error bars show the mean ± SD. Groups were compared using a two-sided Mann–Whitney U test (*** P < 0.001; ****P<0.0001).

These baseline expression differences were evident in the absence of detectable increases in vascular leakage or colonic CD45^+^ cell counts. Figure 5C shows ten additional genes selected for their roles in endothelial adhesion, junctional and matrix regulation, or vascular growth. Each met the adjusted P < 0.05 threshold at baseline only. Among these genes, *Icam1* and *Vcam1* were expressed at higher levels in EpoTg6 endothelial cells, extending the adhesion-related profile already evident from increased *Madcam1* expression (Figure 5A,C). Increased *Lrg1* and reduced *Spry4* expression also highlighted changes in regulators of vascular growth responses. Together, these findings identify a pre-existing endothelial expression profile in EpoTg6 mice that may shape the vascular response to subsequent injury.

### Adhesion marker expression in active IBD and circulating EPO during remission

The higher baseline expression of *Madcam1, Icam1* and *Vcam1* in EpoTg6 colonic endothelial cells prompted us to examine the corresponding adhesion markers in human IBD (27). All three transcripts were expressed at higher levels in inflamed colonic biopsies from patients with active IBD compared to control biopsies (Figure 5D). Expression of the selectins *SELE* and *SELP* and the hemostasis-associated gene *VWF* was also higher in active IBD (28, 29) (Supplementary Figure 5B). The corresponding mouse genes featured in selected GSEA leading-edge subsets. *Vwf* contributed to Hallmark Apical Junction enrichment at baseline, and *Sele* and *Selp* contributed to GO Inflammatory Response enrichment on day 4. *Selp* also contributed to the day-4 lipopolysaccharide-binding leading edge (Figure 4B). At baseline, *Vwf* and *Selp* showed nominal increases (unadjusted P < 0.05).

We separately asked whether circulating EPO differed outside active disease. Despite normal hemoglobin concentrations, patients in clinical and biochemical remission exhibited twofold higher median serum EPO levels than healthy controls (14.4 mU/mL in 44 patients versus 7.7 mU/mL in 30 controls, P = 0.0007, Figure 5E).

Taken together, the human data connect two features of the EpoTg6 model to distinct clinical settings. The adhesion-related changes already present in untreated EpoTg6 mice were also observed in inflamed mucosa from patients with active IBD, while circulating EPO was elevated in a separate cohort during remission despite normal hemoglobin levels.

### Aortic explants from untreated EpoTg6 mice exhibit enhanced angiogenic sprouting

The baseline endothelial profile and the early colonic vascular phenotype prompted us to ask whether altered vascular responsiveness extended beyond the gut. Baseline changes in *Lrg1*, *Vcam1* and *Spry4*, three regulators implicated in vessel sprouting, provided a rationale for assessing angiogenic outgrowth (30–32).

Aortic rings from untreated WT and EpoTg6 mice were embedded in type I collagen and cultured under matched conditions for five days. Sprouting provided an integrated readout of the vascular tissue response to explant preparation and growth-supporting culture conditions (22).

EpoTg6 explants produced more sprouts per ring than WT explants (Figure 6A,B). EpoTg6 rings also had a larger perimeter (Figure 6C), and total sprout length was greater even after normalization to ring perimeter (Figure 6D). EpoTg6 rings had a lower proportion of sprouts in the 0–50 µm category and a higher proportion in the >50–100 µm category (Figure 6E). In separate experiments, treatment of WT rings with EPO, TNFα or their combination did not significantly increase sprout number or total sprout length under the conditions tested (Supplementary Figure 6).

**Figure 6.**
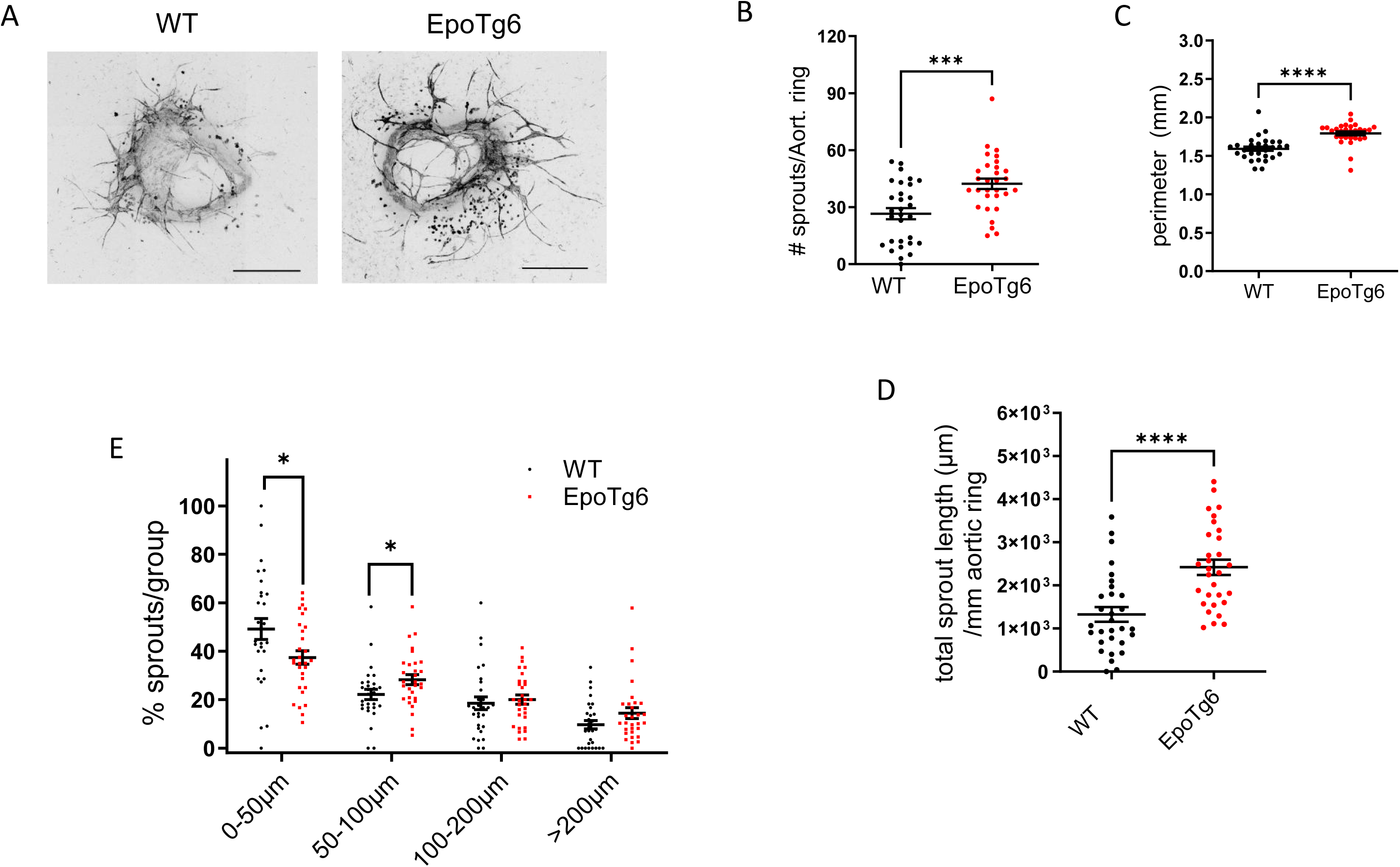
Aortic tissue from untreated EpoTg6 mice shows enhanced angiogenic outgrowth *ex vivo*. (A) Mouse aortic rings derived from WT and EpoTg6 mice were embedded into collagen matrix. Representative fluorescence images of paraformaldehyde-fixed and Isolectin GS-IB4 (Griffonia simplicifolia isolectin B4)-stained rings after 5 days. Images are total projections of Z-stacks of the entire aortic rings. Inverted immunofluorescence images (grayscale values) are shown to enhance visibility of sprouts. Scale bars, 500μm. (B) Number of sprouts per aortic ring. (C) Aortic-ring perimeter per genotype. (D) Total sprout length normalized to ring perimeter. (E) % of sprouts in the indicated length categories: 0–50, 50–100, 100–200 and >200µm. Analyses in Figure 6B–E were performed at the level of individual aortic rings, with 29–30 rings obtained from four donor mice per genotype (represented as mean ± SEM). Statistical significance in B-D was determined using a Mann–Whitney U-test. The percentage of sprouts within each length category was compared between WT and EpoTg6 mice using two-tailed unpaired Welch’s t-tests, with Bonferroni correction across the four comparisons (*P<0.05; ***P<0.001; ****P<0.0001).

Together with the early colonic vascular changes, enhanced aortic sprouting supports a working model in which chronic EPO excess alters the baseline vascular state and heightens its response to subsequent challenge.

## Discussion

To our knowledge, this is the first study to show that sustained EPO excess established before the onset of intestinal injury aggravates subsequent experimental colitis. In EpoTg6 mice, increases in colonic vascular area and leakage preceded detectable genotype-dependent differences in mucosal injury and leukocyte accumulation. Endothelial expression differences were already evident before DSS exposure, and vascular tissue from untreated EpoTg6 mice even showed enhanced sprouting *ex vivo*. Together, these observations place the vascular state before injury in the context of the subsequent disease response.

The timing of the colonic phenotype implicates the vasculature early in the response to DSS. Endothelial IFN-γ signaling has been shown to disrupt VE-cadherin organization, and preservation of vascular barrier function ameliorates experimental colitis (33). Longitudinal imaging likewise detected gut vascular barrier alterations before conventional inflammatory markers and epithelial changes in DSS- and T-cell-transfer-induced colitis (16). In our study, more extravascular dextran leakage sites were detected in EpoTg6 mice on day 4, when the oral FITC-dextran assay showed no detectable genotype difference in intestinal permeability. The greater tissue-level vascular leakage could reflect a larger vascular network, greater permeability of individual vessels, or both. At the same time, endothelial gene sets associated with inflammation and microbial sensing were positively enriched, whereas sets associated with vascular organization and morphogenesis were negatively enriched. This combination is consistent with inflammatory vascular remodeling (34). The pooled protein array provided complementary evidence of early changes in angiogenesis-associated proteins. The structural basis of the greater PECAM-1-positive area, including the relative contributions of vessel formation and dilation, remains unresolved.

The baseline profile provides a context for this early response. Changes in adhesion and innate immune response genes coexisted with changes in junctional, matrix and vascular growth regulators before any detectable increase in colonic leakage or leukocyte accumulation. A similar phenomenon has been described in pulmonary vascular disease, where phenotypically silent *Bmpr2* mutations predisposed rats to severe remodeling after an inflammatory challenge (35). A separate study demonstrated endothelial inflammatory memory through persistent chromatin remodeling and amplified responses to subsequent stimulation (36). In our model, baseline enrichment of Hallmark IL6–JAK–STAT3 signaling and increased expression of *Icam1, Vcam1, Cd14* and *Lrg1* overlapped with features of that stimulus-responsive program. In particular, JunB knockdown reduced IL-6-induced LRG1 expression in that study (36). These parallels motivate the hypothesis of endothelial priming. Testing it would require determining whether the response persists after longtime EPO withdrawal and whether it is accompanied by durable chromatin changes.

The aortic-ring assay extended this observation to a distinct vascular bed and a different challenge. Enhanced endothelial sprouting from untreated EpoTg6 aortic explants under matched culture conditions shows that altered responsiveness was evident after explant preparation and exposure to a growth-supporting environment. Baseline changes in *Lrg1, Vcam1* and *Spry4* in colonic endothelial cells are relevant in this context because these genes regulate angiogenic responses (30–32). The explant response was detectable outside the circulation and may therefore again reflect adaptations or priming acquired *in vivo*. Short-term EPO supplementation did not reproduce the enhanced outgrowth under the conditions tested.

Exposure duration and cellular context may help explain why EPO has different effects across models. EPO has been shown to ameliorate experimental colitis by suppressing macrophage NF-κB-dependent inflammatory signaling (3). In our study, EPO administration initiated four weeks before DSS aggravated colitis in WT mice, extending the susceptibility phenotype beyond lifelong transgenic overexpression. A significant treatment effect was not detected in mice with reduced endothelial EpoR expression, despite a preserved hematocrit response to EPO. This pattern is consistent with a contribution of endothelial EPOR signaling, which could be tested directly by comparing treatment effects across genotypes. Systemic effects may also contribute. Previous work in EpoTg6 mice documented attenuation of the endothelial surface layer in the setting of severe erythrocytosis (10). Inducible endothelial EPOR deletion and control of hematocrit would help resolve the relative contributions of receptor signaling and erythrocytosis.

The shared increase in *MADCAM1, ICAM1* and *VCAM1* links the baseline endothelial profile in EpoTg6 mice to adhesion-related changes in inflamed human IBD mucosa (27). In a separate cohort, higher serum EPO levels were observed during clinical and biochemical remission despite normal hemoglobin. Whether this elevation persists and tracks with vascular changes or with the risk or severity of a subsequent flare will be a further question for longitudinal studies.

Taken together, our experimental findings support a second-hit working model in which sustained EPO excess alters the vascular state and heightens its response to a subsequent challenge. They also raise a clinically relevant question: whether prolonged treatment with erythropoiesis-stimulating agents potentially increases vascular susceptibility to inflammatory injury in patients.

## Availability of data and materials

The RNA-sequencing data generated in this study are available in Zenodo at https://doi.org/10.5281/zenodo.23336217. Materials are available from B.W. upon reasonable request.

## Authors’ contributions

A.L. performed most of the experiments, analyzed the data and wrote parts of the manuscript. A.K. provided technical expertise. S.V.W., T.L. and D.L. contributed the human IBD data and analyses. A.S. performed the bioinformatics analyses. A.K.-v.A. performed the aortic sprouting assays and analyses. S.A. and N.O. contributed to data analysis and interpretation. M.G. provided research materials and scientific information about the Tg6 mice. T.C. and K.F. contributed to data interpretation and discussion, and revised the manuscript. D.H. and M.M.Z. contributed to data interpretation and discussion and revised the manuscript. B.W. designed and supervised the study, analyzed the data, and wrote the manuscript. All authors discussed the results and commented on the manuscript.

## Acknowledgements

We thank Prof. Dr. D. Aust, Institute of Pathology, University Hospital Carl Gustav Carus Dresden for the histopathological evaluation of colonic tissue sections. We also thank Dr Hong Wu (UCLA) for sharing the EpoR-floxed mouse line.

