## Supplementary Figures for "Chronic erythropoietin excess alters vascular responsiveness and aggravates experimental colitis"

### Supplementary Figure 1

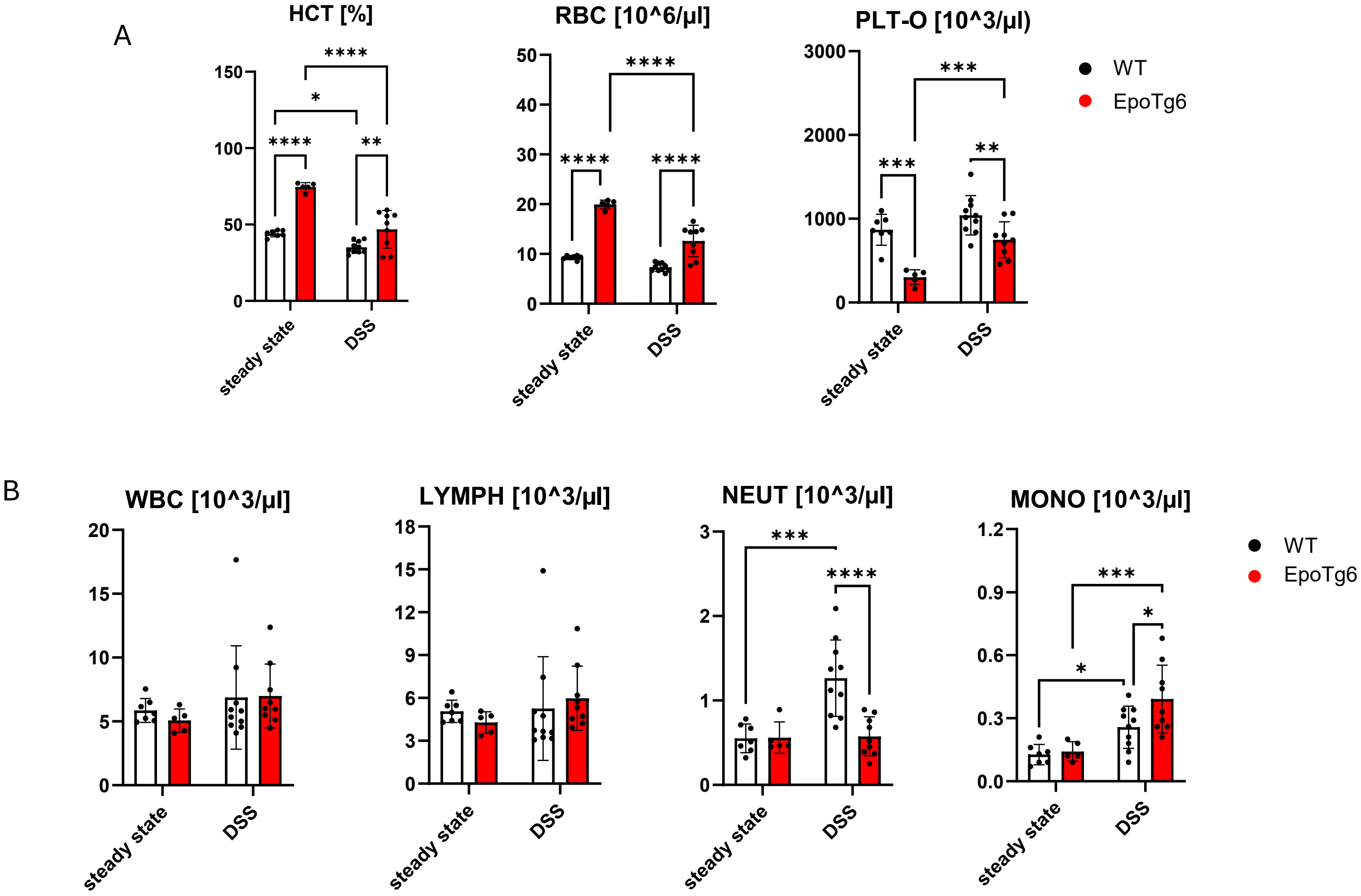


**Supplementary Figure 1. Peripheral blood profiles before and after DSS exposure**

Peripheral blood parameters in WT and EpoTg6 mice under steady-state conditions and after eight days of DSS treatment. (A) Hematocrit (HCT), red blood cell concentration (RBC) and optical platelet concentration (PLT-O). (B) Total white blood cell (WBC), lymphocyte (LYMPH), neutrophil (NEUT) and monocyte (MONO) concentrations. Units are indicated on the axes. Each point represents an individual mouse. Statistical significance was assessed by two-way ANOVA with genotype and condition (steady state versus DSS) as factors, followed by Šídák’s multiple-comparisons test to compare genotypes within each condition and conditions within each genotype. *P $<0.05$, **P $<0.01$, ***P $<0.001$, ****P $<0.0001$. All graphs are represented as mean $\pm$ SEM.

### Supplementary Figure 2

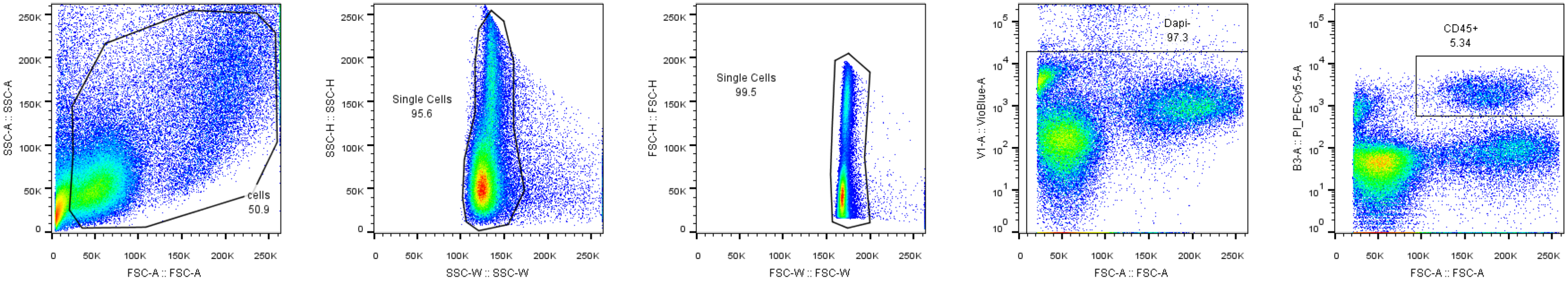


**Supplementary Figure 2. Flow-cytometric identification of colonic leukocytes**

Representative gating strategy used to identify CD45-positive leukocytes in colon-cell suspensions for Figure 2B. From left to right, cells were selected by forward and side scatter, singlets were identified using side-scatter and forward-scatter pulse geometry, dead cells were excluded by DAPI staining, and viable CD45-positive cells were identified. The proportion of CD45-positive cells among viable singlets was combined with the corresponding absolute cell counts obtained using the MACSQuant analyzer to calculate the total number of CD45-positive cells per colon shown in Figure 2B. Numbers indicate the percentage of events within each gate relative to its parent population. The example shows a WT mouse on day 4 of DSS exposure. FSC, forward scatter; SSC, side scatter.

### Supplementary Figure 3

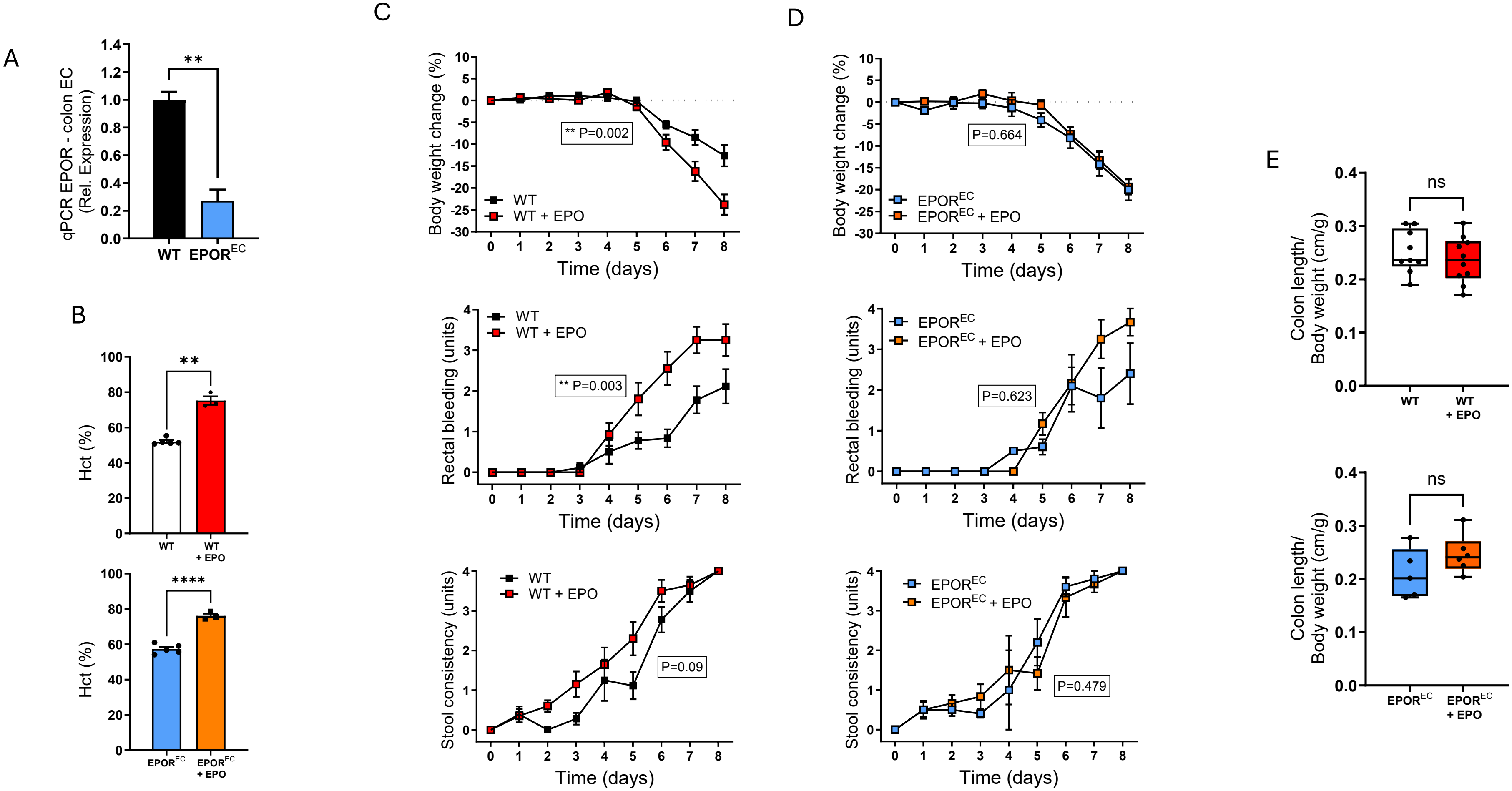


**Supplementary Figure 3. Validation and clinical characterization of prolonged EPO treatment in WT and $EPOR^{EC}$ mice**

(A) Relative EpoR transcript expression measured by quantitative PCR in sorted colonic endothelial cells from WT and Flk1:Cre-EpoR-floxed mice ($EPOR^{EC}$), normalized to WT. (B) Hematocrit in WT and $EPOR^{EC}$ mice with or without prolonged EPO administration (after 4 weeks of continuous EPO delivery via osmotic pump - before DSS experiment). (C,D) Body-weight change, rectal bleeding and stool-consistency scores during DSS treatment in WT mice (C) and $EPOR^{EC}$ mice (D), corresponding to the DAI analyses in Figure 3D,E. (E) Colon length normalized to body weight at the end of the DSS experiment in WT mice (upper plot) and $EPOR^{EC}$ mice (lower plot), with or without EPO treatment. EPO was delivered by osmotic pumps for four weeks before DSS exposure and maintained during DSS treatment. Statistical significance in A, B and E was determined using an unpaired t-test with Welch’s correction (ns: not significant; $**P<0.005$; $****P<0,0001$). Clinical trajectories in C and D were analyzed separately within each genotype using mixed-effects models fitted by restricted maximum likelihood (REML), with time as the repeated factor and EPO treatment as the between-subject factor. Geisser–Greenhouse correction was applied. Displayed P values indicate time $\times$ EPO-treatment interactions. A & B are represented as mean $\pm$ SEM; Data in E is represented as box & whisker plots showing all data points with whiskers from min to max.

### Supplementary Figure 4

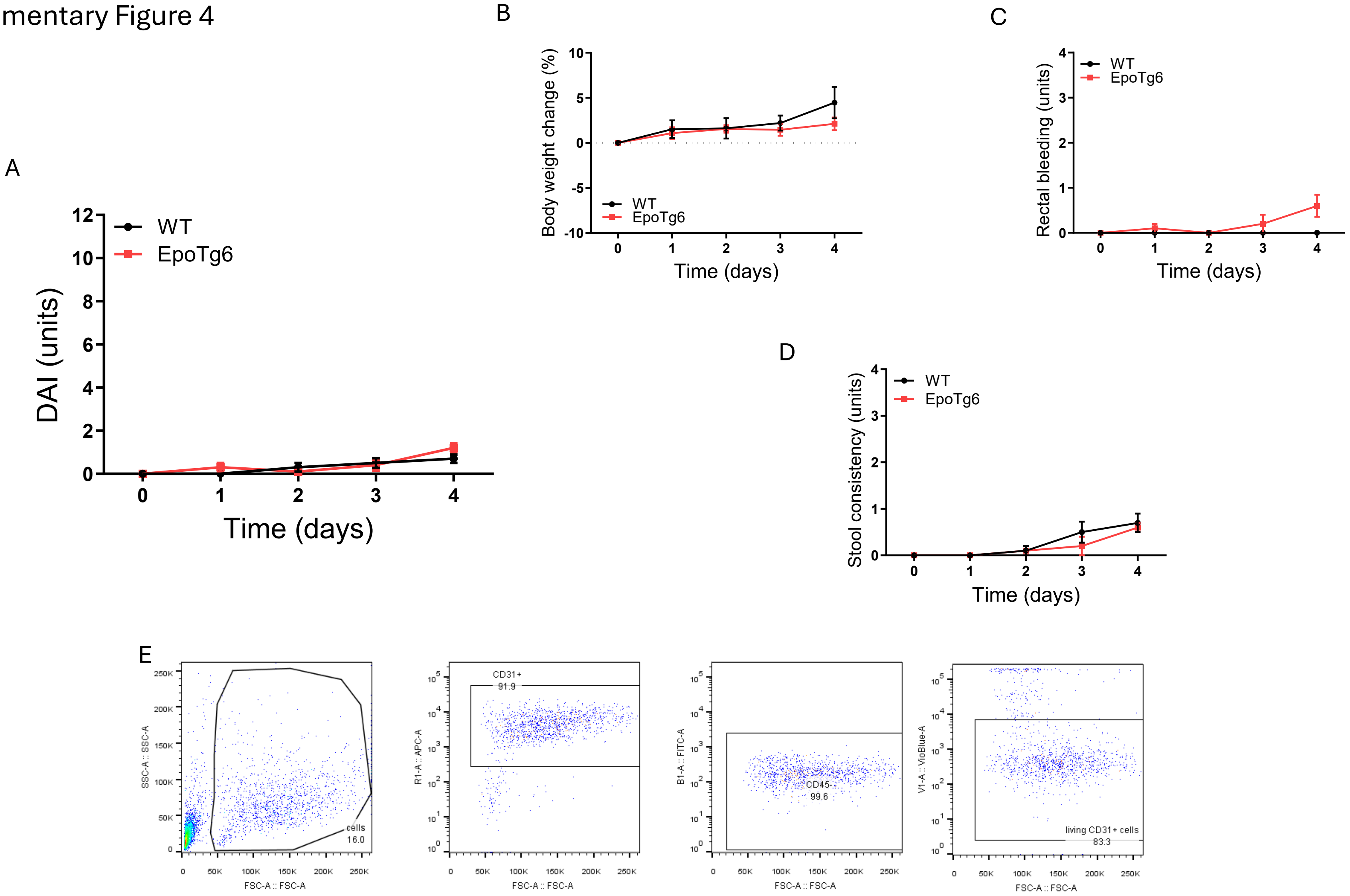


**Supplementary Figure 4. Clinical course and endothelial-cell isolation in the day-4 RNA-sequencing cohort**

WT and EpoTg6 mice were monitored during the four-day DSS experiment used for colonic endothelial RNA sequencing. (A–D) DAI (A), body weight changes relative to day 0 (B), rectal bleeding score (C) and stool-consistency score (D). Clinical trajectories are presented descriptively; no inferential statistical comparisons were performed. (E) Representative flow-cytometric pre-sorting gating strategy for endothelial-cell isolation. The final population comprised viable CD31-positive, CD45-negative endothelial cells. Numbers within gates indicate percentages of the respective parent populations. $n = 3$ biological RNA-sequencing samples per genotype.

### Supplementary Figure 5

A

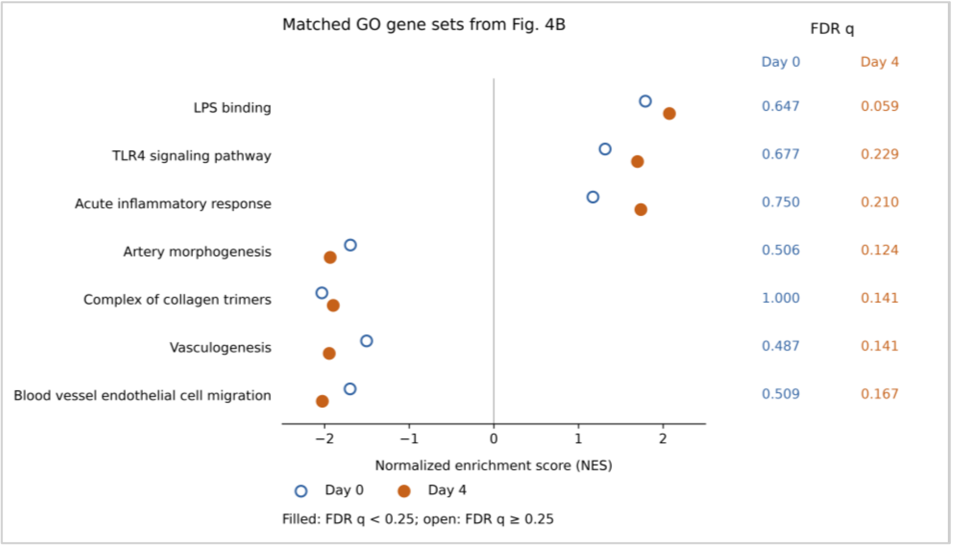


B

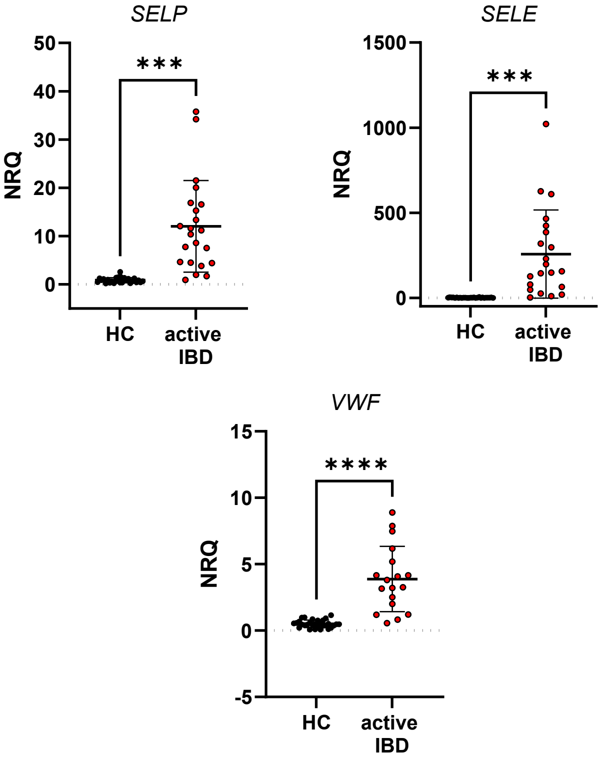


**Supplementary Figure 5. Colonic endothelial GO enrichment before and after DSS exposure and vascular marker expression in active human IBD.**

**(**A) Normalized enrichment scores (NES) for the seven GO gene sets shown in Figure 4B, calculated separately for EpoTg6 versus WT colonic endothelial cells at baseline (day 0) and after four days of DSS exposure (n = 3 mice per genotype at each time point). Blue open circles denote day 0 and orange filled circles denote day 4. Open and filled symbols indicate FDR $q \geq 0.25$ and FDR $q < 0.25$, respectively. The corresponding q values are shown on the right. Positive and negative NES indicate enrichment toward higher and lower expression in EpoTg6 cells, respectively. (B) Relative expression of *SELP, SELE* and *VWF* in colonic mucosal biopsies from healthy controls (HC) and patients with active IBD. Transcript levels were measured by RT-qPCR, normalized to *SDHA* and expressed as normalized relative quantities (NRQ). Each dot represents one participant. Bars and whiskers show mean ± SD. Sample sizes for HC and active IBD, respectively, were 29 and 22 for *SELP*, 27 and 21 for *SELE*, and 30 and 18 for *VWF*. Groups were compared using two-sided Mann–Whitney U tests (***$P<0.001$, **** $P < 0.0001$).

### Supplementary Figure 6

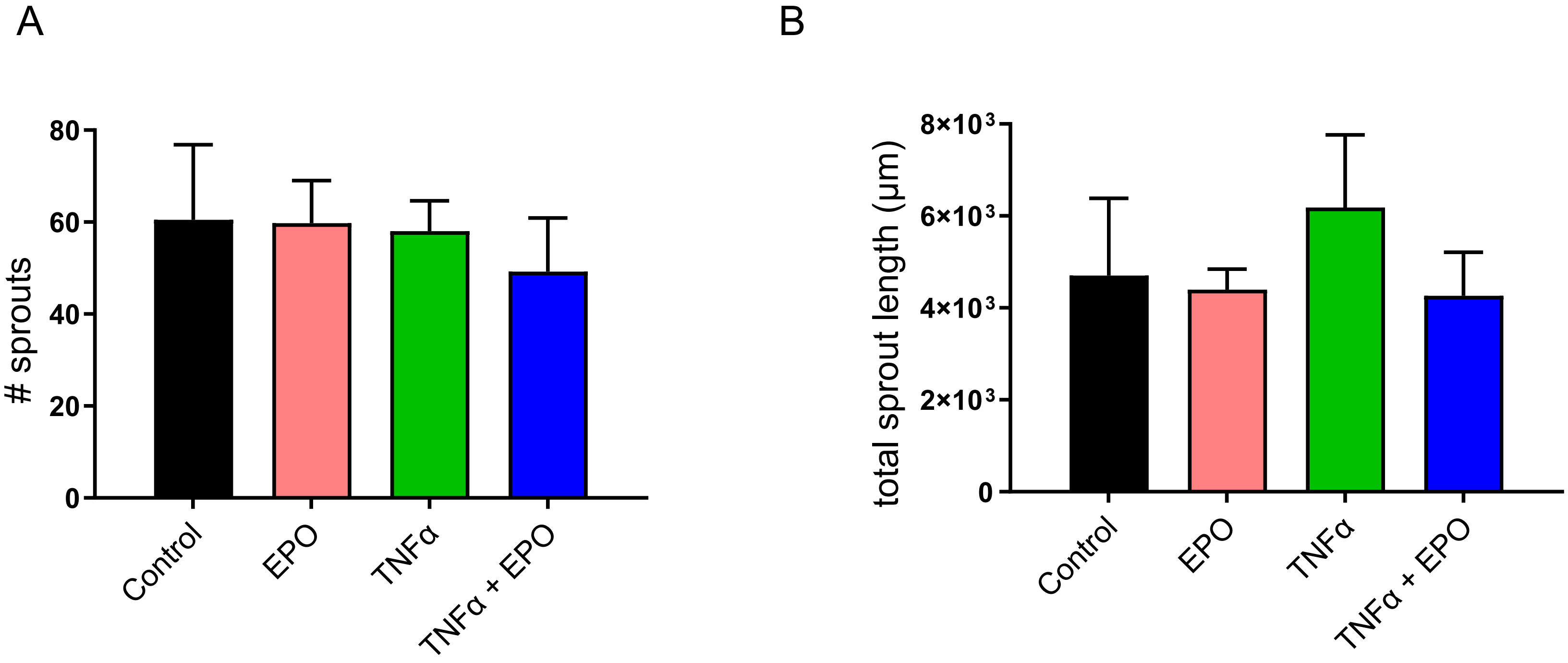


**Supplementary Figure 6. Acute EPO and TNFα treatment do not detectably increase WT aortic-ring sprouting under the tested conditions.** Aortic rings from WT mice were embedded in type I collagen and cultured for five days with EPO (0.5 U/ml), TNFα (20 ng/ml), their combination, or control medium. (A) Total sprout number per ring. (B) Total sprout length per ring. Sprouting was assessed after lectin staining and image analysis (n=4 WT-rings per group). Statistical significance was determined using an unpaired t-test with Welch’s correction. Data is represented as mean ± SEM.
