## Supplementary Tables for "Chronic erythropoietin excess alters vascular responsiveness and aggravates experimental colitis"

**Table 1: Primer sequences used for mouse RT-qPCR**

| Gene Symbol | Forward Primers (5’-3’) | Reverse Primers (5’-3’) |
| --- | --- | --- |
| *EPOR* | AGACTTGGTGTGTTTCTGGGAG | TGGTGCAGGCTACATGACTTTC |
| *EF2* | AGGCCGCCATGGGTATTAAG | TTCAGACCTGTGGACACCACC |
| *mTBP* | TCTACCGTGAATCTTGGCTGTAAA | TTCTCATGATGACTGCAGCAAA |

**Table 2A: Patient characteristics of the first cohort (HC vs active IBD)**

| **Variables** | **HC**  **n=31** | **Active IBD**  **n=25** |
| --- | --- | --- |
| **Age** (years), mean | 52 | 37 |
| **Sex**, n |  |  |
| Female: | 11 | 14 |
| Male: | 20 | 11 |
| **Montreal score**, n |  | L1: 0 |
|  |  | L2: 5 |
|  |  | L3: 7 |
|  |  | L3+L4: 1 |
|  |  | E1: 1 |
|  |  | E2: 5 |
|  |  | E3: 2 |

Age: missing data n=1; Montreal score: missing data n=4. L1: solely ileal disease, L2: solely colonic disease, L3: ileal and colonic disease, L3 + L4: ileal, colonic and upper gastrointestinal tract disease, L4: upper gastrointestinal tract disease; E1: ulcerative proctitis, E2: left-sided UC, E3: pancolitis.

**Table 2B: Patient characteristics of the second cohort (HC vs IBD remission)**

| **Variables** | **HC**  **n=30** | **IBD remission**  **n=44** |
| --- | --- | --- |
| **Age** (years), mean | 51 | 46 |
| **Sex**, n |  |  |
| Female: | 20 | 20 |
| Male: | 10 | 24 |
| **Montreal score**, n |  | L1: 5 |
|  |  | L2: 8 |
|  |  | L3: 17 |
|  |  | L3+L4: 5 |
|  |  | E1: 1 |
|  |  | E2: 1 |
|  |  | E3: 7 |

L1: solely ileal disease, L2: solely colonic disease, L3: ileal and colonic disease, L3 + L4: ileal, colonic and upper gastrointestinal tract disease, L4: upper gastrointestinal tract disease; E1: ulcerative proctitis, E2: left-sided UC, E3: pancolitis.

**Table 3: Human sequences of used qRT-PCR primers**

| Gene Symbol | Forward Primers (5’-3’) | Reverse Primers (5’-3’) | Primer efficiency |
| --- | --- | --- | --- |
| *hSDHA* | TGGGAACAAGAGGGCATCTG | CCACCACTGCATCAAATTCATG | 92% |
| *hICAM1* | ACGGATGCCAGCTTGGGCAC | GGGAGCTCCGTGAGGCCAGA | 99% |
| *hVCAM1* | CCTGGACCCCGGATTGCTGC | ACCTTCCCGCTCAGAGGGCT | 109% |
| *hMADCAM1* | GGGAGAAGTGATCCCAACAGG | CGTTTCCAGAGGTGATACGTG | 102% |
| *hvWF* | GGCTCCTCCAGGCTGTCCGA | GTACTCCACCACGGCCACGC | 95% |
| *hSELE* | GGTTTGGTGAGGTGTGCTC | TGATCTTTCCCGGAACTGC | 110% |
| *hSELP* | ACTGCCAGAATCGCTACACAG | CACCCATGTCCATGTCTTATTGT | 93% |

hSDHA, human succinate dehydrogenase complex subunit A; ICAM1, human intercellular adhesion molecule 1; VCAM1, human vascular cell adhesion molecule 1; MADCAM1, human mucosal addressin cell adhesion molecule 1; VWF, human von Willebrand factor; hSELE, human selectin E; hSELP, human selectin P;
